# Maternal-effect *dnd1* variants induce high rates of offspring sterility in Atlantic salmon, with temperature-modulated penetrance

**DOI:** 10.64898/2026.12.02.770817

**Authors:** Marlen C. Rice, Hilal K. Güralp, Szymon Prusek, Lene Kleppe, Erik Kjærner-Semb, Anne Hege Straume, Kai O. Skaftnesmo, Rolf B. Edvardsen, Rüdiger W. Schulz, Anna Wargelius

## Abstract

Genetic introgression from farmed Atlantic salmon into wild populations remains a major obstacle to sustainable aquaculture. Here, we identify a previously unrecognized maternal-effect of *dead end 1* (*dnd1*) mutations on germline development in Atlantic salmon whereby fertile mutant females produce predominantly sterile offspring. Two distinct missense alleles affecting the Dnd1 RNA recognition motif, *dnd1^L73Q^* and *dnd1^F74V^*, each in trans with a null allele, resulted in high proportions of sterile germ cell-free offspring. An F0 crispant female carrying the germline genotype of *dnd1*^L73Q/-^ produced 93% (40/43) sterile offspring. Similarly, an independently generated F1 *dnd1*^F74V/-^ female produced 67% (36/54) sterile offspring when embryos were incubated at 6°C. This further increased to 99% (95/96) sterility when the embryos were incubated at 10°C. Surprisingly, even heterozygous *dnd1*^+/−^ females produced sterile offspring, with sterility rates modulated by temperature, increasing from 0% at 4°C to 18% at 6°C and 28% at 8°C. The germ cell-free phenotype was associated with maternal *dnd1* genotype rather than offspring genotype, demonstrating a pronounced maternal effect on germline development in Atlantic salmon. In contrast, zebrafish carrying the corresponding *dnd1*^L79Q/−^ genotype exhibited pronounced male sex bias and partial zygotic sterility without maternal-effect germline loss. These results reveal a previously unrecognized susceptibility to *dnd1* mediated maternal-effect sterility in Atlantic salmon and demonstrates a method for large-scale production of sterile fish in aquaculture.

**Significance Statement:** The reproductive capacity of vertebrates depends on the establishment of a remarkably small population of primordial germ cells during embryogenesis. We show that germline establishment in Atlantic salmon is highly sensitive to maternal *dnd1* genotype and further modulated by incubation temperature. Fertile females carrying specific *dnd1* mutations produced large proportions of germ-cell-free sterile offspring or offspring with only one fertile gonad, independently of zygotic genotype. In stark contrast, zebrafish mothers carrying analogous *dnd1* mutations produced no sterile offspring. These findings reveal a previously unrecognized susceptibility to *dnd1*-mediated maternal-effect sterility in Atlantic salmon, although the underlying molecular mechanism remains unknown. This phenomenon provides a potential breeding-based strategy for the large-scale production of sterile offspring for biocontainment of sea-cage-farmed salmon.

## Introduction

Germ cell specification is orchestrated by a suite of factors whose origin and mode of action differ among vertebrates. Such factors are zygotically expressed in mammalian embryos, whereas in most egg-laying vertebrates these are initially maternally supplied (Strome and Updike, 2015). These maternally contributed factors restrict the primordial germ cells (PGCs) to a small population of founder cells, of typically 30–50 PGCs in fish (Chu et al., 2025; Nagasawa et al., 2013; Ye et al., 2019), which eventually populate the gonads, give rise to the germ cell lineage that subsequently develops into mature gametes. Thus, lifelong reproductive capacity depends initially on a remarkably small population of PGCs, yet how sensitive PGCs are to reductions in maternal germline determinants remains poorly understood.

An extreme consequence of disrupting this maternal program is maternal-effect sterility, or grandchildlessness, in which fertile mothers produce sterile germ cell-free (GCF), but otherwise healthy offspring (Schupbach and Wieschaus, 1986; Spurway, 1948). In zebrafish, maternal-effect mutations in several maternally provided germline factors, including *nanos3*, *rbm24a*, and *tdrd6a/b*, result in sterile offspring (Consorte et al., 2026; Draper et al., 2007; Zhang et al., 2025). These studies demonstrate that maternal-effect sterility can be achieved in zebrafish, but whether such mechanisms are conserved or differ across teleosts, remains unknown. Because most studies have relied on null alleles, it also remains unclear whether factor activity functions as a binary requirement or whether modest reductions are sufficient to destabilize the establishment of PGCs.

Dead end 1 (*dnd1*), a functional partner of Nanos3, provides an opportunity to address this question. Dnd1 is essential for PGC survival and identity (Gupta et al., 2026; Niimi et al., 2019; Weidinger et al., 2003; Westerich et al., 2023; Youngren et al., 2005) and loss of *dnd1* function results in germ cell loss across multiple teleost species, including Atlantic salmon (Fujihara et al., 2022; Hong et al., 2016; Wargelius et al., 2016; Xu et al., 2024). Together Dnd1 and Nanos3 occupy a central position in the regulatory network governing PGC identity (Nishimura and Fujimoto, 2025; Wang et al., 2023). Despite its widespread use as a target for genetic sterility in fish, *dnd1* has not been implicated in maternal-effect sterility. Understanding whether partial reductions in maternal Dnd1 can disrupt germline establishment also has practical relevance for aquaculture, where reliable, industrially-scalable sterility is sought for genetic biocontainment and prevention of precocious maturation and other reproductive-associated conditions (Bolstad et al., 2021; Bourret et al., 2011; Karlsson et al., 2016; McClure et al., 2007; Mobley et al., 2021; Taranger et al., 2012).

Here we describe two hypomorphic maternal-effect *dnd1* alleles, identified during efforts to develop genetic sterility strategies in Atlantic salmon (Güralp et al., 2020; Wargelius et al., 2016). Salmon dam’s carrying a single amino-acid substitution in *dnd1* (L73Q or F74V), located in Dnd1 RNA recognition motif 1 (RRM1) in trans with a null allele, produced high rates of offspring sterility independent of their zygotic genotype (67-99%). Moreover, even *dnd1*^+/-^ dams produced substantial maternal-effect sterility when embryos were exposed to mild heat stress (28% at 8°C). In contrast, recreating the equivalent allelic combination in zebrafish failed to produce the maternal-effect sterility. Together these findings reveal that germline establishment in Atlantic salmon occurs near a critical threshold of maternal Dnd1, where modest genetic and environmental perturbations can profoundly alter lifelong reproductive capacity.

## Results

### A maternal *dnd1* L73Q allele causes highly penetrant nonzygotic sterility

Previous CRISPR/Cas9 mutagenesis experiments targeting *dnd1* generated several highly mosaic yet fertile Atlantic salmon founders with extensive somatic mutation rates (Güralp et al., 2020). Following evaluation of egg and sperm quality, three males and three females were selected for breeding. Germline sequencing identified three females, designated Jane, Susie Q and Vivian, of which two of these (Jane and Susie Q) produced genetically uniform eggs despite somatic mosaicism (**Fig. 1A-C; Fig. S1A–B**). Susie Q carried a *dnd1*^L73Q/-^ germline genotype, whereas Jane carried a *dnd1*^+/-^ genotype in her gametes. Likewise, although the selected male founders remained mosaic in the soma, (∼100% somatic mutation rate) their germlines were essentially *dnd1*^+/-^ (**Fig. S1C–D**), consistent with the requirement for functional *dnd1* during germline development in male mouse (Niimi et al., 2019).

**Figure 1.**
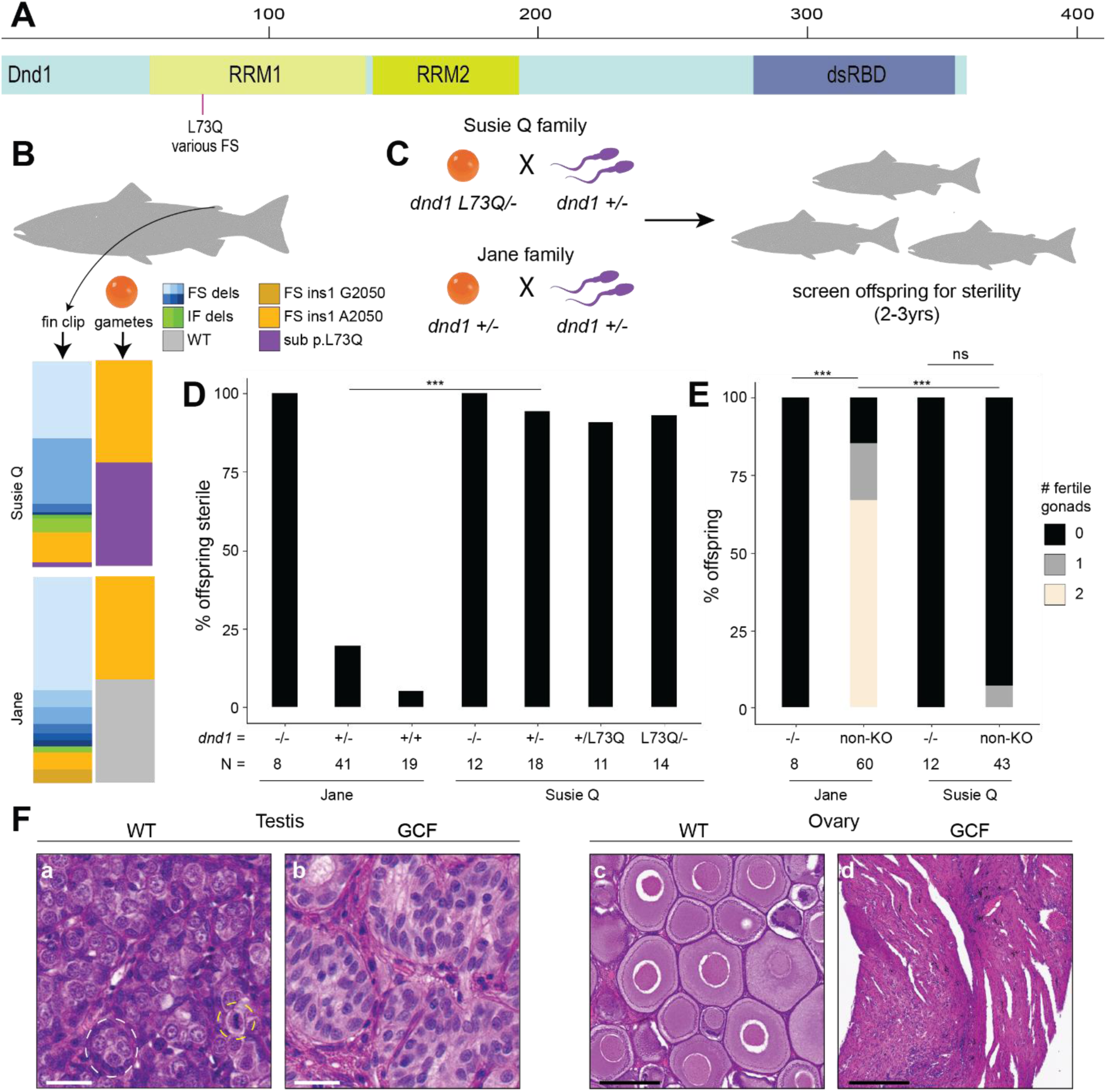
Maternal dnd1 germline mutations induce high rates of non-zygotic sterility. (A) Dnd1 protein schematic showing location of L73Q substitution and various FS mutations in the F0 Crispants used for these experiments. (B) Two dams with extremely high levels of *dnd1* mutations in the soma, but only two alleles recovered in the germline. FS = frameshift mutations, IF = in-frame mutations. (C) Experimental design for screening maternal-effect sterility. (D) Results of dissections, qPCR and histology summarized as percentages of sterile animals per genotype. N=123. Fisher’s exact ***P < 0.0001. Note: one female offspring (genotype: *dnd1*^+/L73Q^) with a developing ovary visualized from ultrasound was not dissected or included in these results in the hopes of preserving the L73Q allele. (E) Graph of offspring showing number of fertile gonads per fish separated by genotype. 1 and 2 indicate one or two fertile gonads, respectively Note non-KO for Susie Q offspring includes L73Q/- offspring. All other animals in the non-KO groups have at least one WT allele. χ² ***P < 0.0001 (F, a-d) Histological examples from WT and germ cell free animals. (F-a) Testis of an immature male. White circle indicates a group of A_diff_ spermatogonia surrounded by Sertoli cells showing darker staining. Yellow circle indicates a germ cell undergoing mitosis. Jane offspring, *dnd1^+/+^* genotype. (F-b) example of Germ cell-free (GCF) testis. Sertoli cells present in the intratubular area, but no germ cells. Susie Q offspring, *dnd1*^+/L73Q^ genotype. (F-c) ovary of a maturing fertile female. Jane offspring, *dnd1^+/-^* genotype. (F-d) GCF ovary of a female. Susie Q offspring, *dnd1^+/-^* genotype. Note complete absence of oocytes. (F a-b) white scale bar = 25µm. (F c-d) black scale bar = 250µm.

Crosses between Susie Q and a *dnd1*^+/-^ sire produced a surprising phenotype. While all homozygous null offspring were sterile and germ cell-free (**Fig. 1D, F** & **SI Table 1)** as expected, more than 90% of the remaining offspring were also sterile regardless of their zygotic genotype (*dnd1*^+/-^, *dnd1*^+/L73Q^, or *dnd1*^L73Q/-^) (**Fig. 1D** & **SI Table 1)**. Remarkably, the three fertile offspring each developed only one fertile gonad with germ cells, while the other gonad was GCF (**Fig. 1E**), a phenotype hereafter referred to as unilateral gonadal development (1-G). Thus, severe offspring sterility occurred despite the presence of functional zygotic *dnd1* alleles, revealing a pronounced non-zygotic effect associated with the maternal L73Q/− genotype.

### Equivalent allelic combination in zebrafish does not produce maternal-effect sterility

To determine whether the L73Q allele in salmon represented a more general approach to maternal-effect sterility induction in distantly related teleosts, we produced a corresponding mutation in zebrafish using CRISPR/Cas9 directed HDR (**Fig. 2A** & **Fig. S2**). The corresponding leucine (*Danio rerio* Dnd1 L79 ∼ *Salmo salar* Dnd1 L73) was changed to a glutamine with a silent mutation altering the PAM site to prevent repeated editing events (**Fig. S2**). AlphaFold3 predictions (Abramson et al., 2024) show minimal change to the tertiary structure in both species due to the leucine-to-glutamine substitution (**Fig. S2B**). While producing L79Q/- zebrafish we noted that there was a significant overabundance of males compared to females with this genotype. Eventually, we recovered three L79Q/- females; which when crossed to WT males, all resulting offspring were fertile (**Fig. 2B**). Indeed, after injecting embryos with GFP-nos1-3′UTR (Köprunner et al., 2001) (n = 27/32 GFP+) PGCs were found to be at the presumptive gonad at 27 hpf and did not differ from the control (n = 18/21 GFP+) (**Fig. 2D**). Thus, unlike the corresponding maternal genotype in Atlantic salmon, *dnd1*^L79Q/−^ zebrafish females produced offspring without detectable maternal-effect sterility.

**Figure 2.**
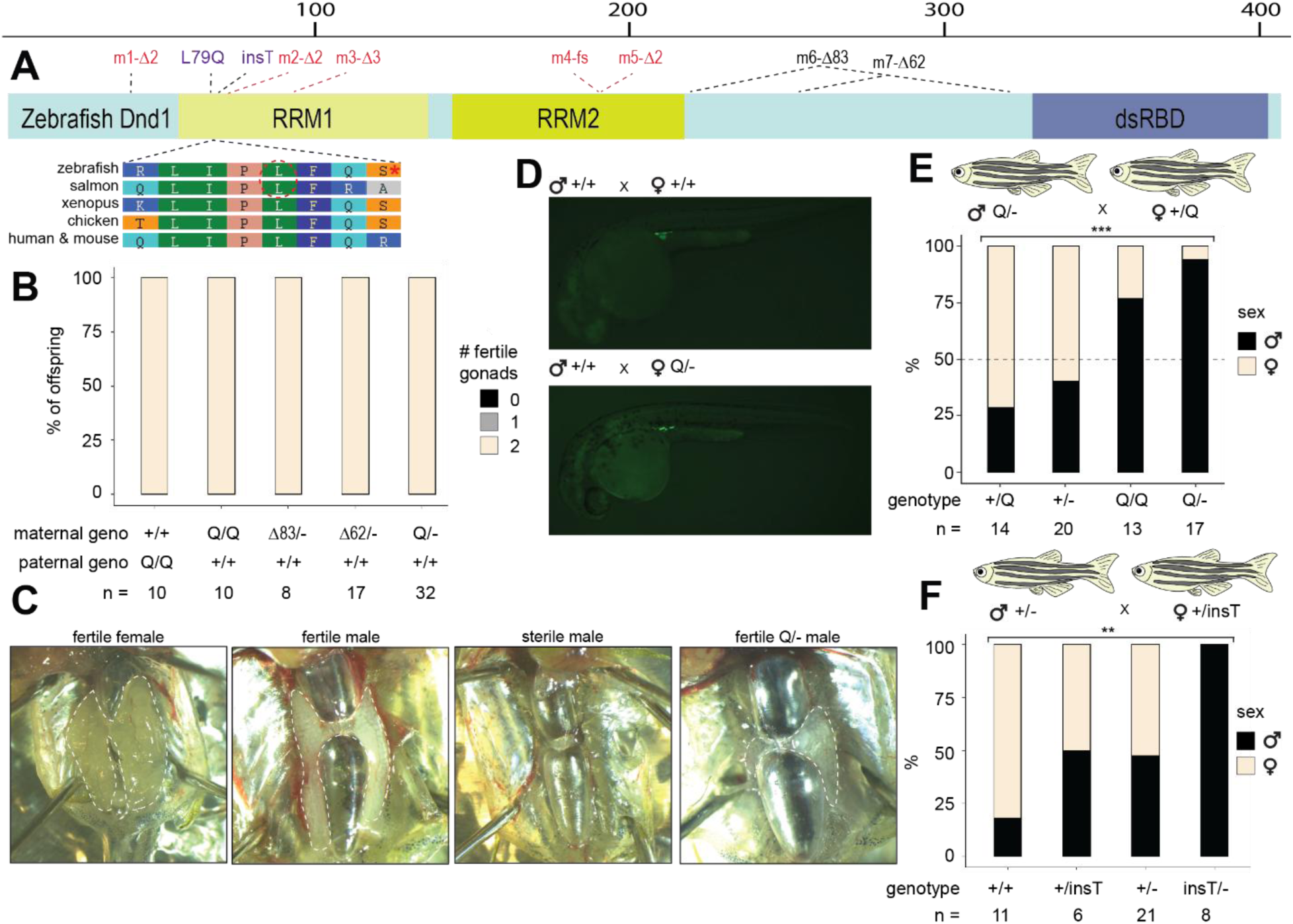
Zygotic *dnd1* mutations drive male sex biases without inducing maternal-effect sterility in zebrafish. (A) Overview of zebrafish Dnd1 protein with highlighted L79Q substitution (circled in red) done to replicate salmon L73Q allele. Red asterisk denotes location of T insertion immediately following S82. Alleles in red represent KOs. (B) Percentage of offspring with number of fertile gonads. Note no loss of fertility in all groups and no unilateral gonad offspring observed. L79Q allele referred to as Q. (C) Images of zebrafish fertility phenotypes observed. Note the abnormal testis morphology in Q/- male (D) Representative images of 27 hpf embryos injected with nos-3’UTR-GFP at 1-cell stage. Note presence of germ cells at presumptive gonads. (E) Sex ratios from 3 crosses pooled together. Cochran-Armitage trend test run assuming that Q allele functions at less than 1/2 of WT allele. \*\*\**P* < 0.0001. (F) Sex ratios of two clutches pooled together. S82_I83insT allele referred to as insT. Cochran-Armitage trend test for increasing male frequency. \*\**P* < 0.01.

### Equivalent allelic combination in zebrafish biases male sex ratio and can cause zygotic sterility

As noted above, *dnd1*^L79Q/-^ females were rare and only a few confirmed fertile females were produced (n = 3) over several months of breeding. While many crosses of a male *dnd1*^L79Q/-^ to female *dnd1*^+/L79Q^ were performed in order to produce sufficient *dnd1*^L79Q/-^ fish a striking pattern in sex ratios appeared after aggregating fish by genotype and sex. If the L79Q allele retains less than half of the activity of a WT allele (such that L79Q/L79Q <WT/-) we can order genotypes by most Dnd1 activity to least: WT/L79Q, WT/-, L79Q/L79Q, and L79Q/-. We find that L79Q/- fish are very likely to be male (∼90%), in addition homozygous L79Q fish also have a high probability of being male as well (∼70%) (**Fig. 2E**). The sex ratio became more balanced in *dnd1*^+/-^ fish and in *dnd1*^+/L79Q^ fish. When crossing *dnd1*^L79Q/-^ males it also became apparent that many batches of eggs were unfertilized although normal male mating behavior was observed. Upon dissecting nine *dnd1*^L79Q/-^ males five were found to be sterile.

### Maternal heterozygosity for a *dnd1* null allele can result in non-zygotic sterility in Atlantic salmon

Unexpectedly, atypical fertility phenotypes were not restricted to the offspring of Susie Q (*dnd1*^L73Q/-^), but also the salmon dam producing heterozygous *dnd1*^+/-^ eggs, Jane, showed a low but appreciable portion of sterile offspring, all of which had at least one WT allele (**Fig. 1D-E** 14%, n = 9). A similar portion of these non-KO offspring also developed with 1-G (**Fig. 1E** 18%, n = 11). While the maternal-effect sterility was far less pronounced than in the offspring of Susie Q, who produced *dnd1*^L73Q/-^ eggs, the ∼30% of offspring with either complete sterility or unilateral sterility demonstrate that the maternal-effect is not restricted to missense/null females but can also occur in the offspring of a *dnd1*^+/−^ dam.

### Elevated temperature exacerbates maternal-effect sterility in salmon

As the crosses from the previous generation revealed that salmon dams producing heterozygous *dnd1^+/−^* eggs can produce sterile offspring, we hypothesized that elevated embryonic incubation temperatures could exacerbate this maternal-effect phenotype. We therefore tested incubation temperatures up to 8°C, a temperature at the upper end of the thermal tolerance range for salmon embryos but regularly used in Atlantic salmon aquaculture. We stripped eggs from an F1 *dnd1*^+/-^ mother and fertilized these with sperm from a control *dnd1^+/+^* male along with a reciprocal control cross. The sibling embryos were divided into three groups incubated at either 4°C, 6°C, or 8°C (**Fig. 3A**). At first feeding, all fish were moved into the same temperature regimes (13°C). The fish were then dissected at ∼1 year of age when ovarian development is easily discernible by the naked eye (**Fig. 3B**). RNA was extracted from all testes and qPCR was run on *gsdf* (non-germ cell Sertoli and granulosa cell marker), *ddx4* (germ cell marker), along with a housekeeping gene (*elf1a*) (Kleppe et al., 2020). The offspring incubated at 8°C exhibited; 28% (n = 26/94) sterility, and an additional 20% (n = 19/94) exhibiting 1-G (**Fig. 3C).** These fertility defects were reduced at 6°C and became rare in siblings incubated at 4°C. Cochran-Armitage trend analysis revealed a significant increase in sterility phenotypes with increasing temperature (2 gonads vs 1 or 0 gonads) *P* < 0.00001 and a highly significant trend when measuring between increasing temperature and sterility (1+ gonads vs 0 gonads, *P* < 0.0001). 1-G occurred on both sides of the fish (left 1-G n = 10, and right 1-G n = 20). The sterility phenotypes occurred independently of sex and zygotic genotype, again supporting a maternal-effect origin (**Fig. S3A-B**).

**Figure 3.**
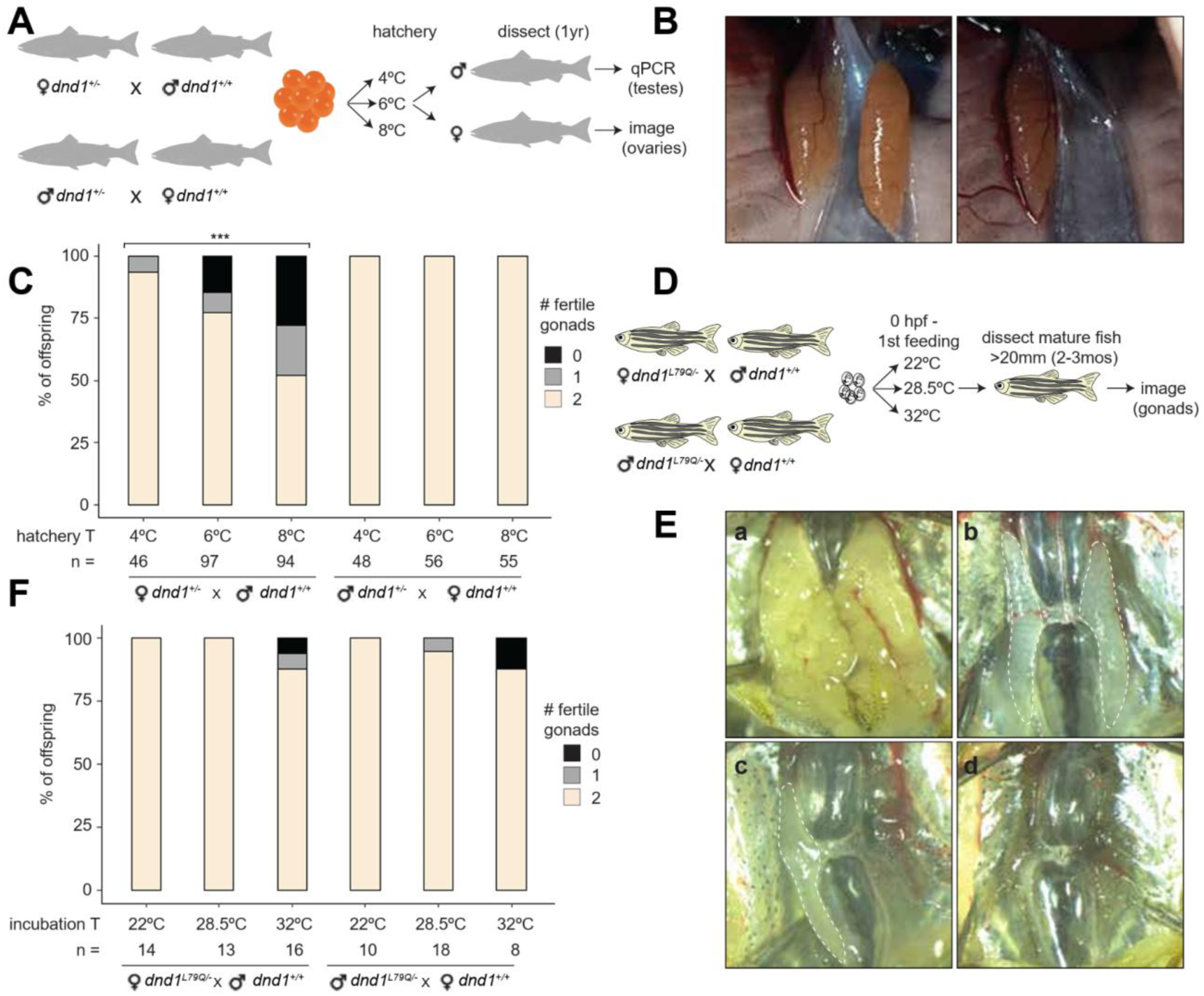
Heat stress increases sterility prevalence in salmon offspring from F1 *dnd1^+/-^* mothers, but not in zebrafish. (A) Schematic of experiment comparing heat stress in siblings with differing maternal *dnd1* contributions (F1 *dnd1^+/+^* or *dnd1^+/-^* mothers). (B) Images of fertile bilateral ovary development and of unilateral fertile ovary development in salmon (C) Combined fertility phenotypes of offspring from experiment. A Cochran-Armitage trend analysis revealed a powerful trend for complete sterility \*\*\**P* < 0.0001 (sterile animals vs 1 or 2 fertile gonad animals) and a stronger trend for sterile phenotypes \*\*\**P* < 0.00001 (sterile and 1 fertile gonad animals vs 2 fertile gonad animals). (D) Schematic for heat trial experiment in zebrafish. (E) fertility phenotypes observed in zebrafish. (E-a) fertile female with bilateral ovaries. (E-b) fertile male with bilateral testes. (E-c) male with unilateral fertile testis. (E-d) Sterile male. (F) Combined fertility phenotypes of offspring from experiment. No statistically significant trend (Cochran-Armitage) or test (Fisher’s exact) was found.

### Temperature stress does not reveal maternal-effect sterility in zebrafish

Given the strong temperature dependence of maternal-effect sterility in salmon, we tested whether elevated temperature could similarly sensitize zebrafish embryos carrying reduced maternal Dnd1 activity. Embryos from *dnd1*^L79Q/-^ males and *dnd1*^L79Q/-^ females crossed out to WT fish were incubated at elevated temperatures (32–34°C) using exposure conditions that produced mild developmental stress but allowed survival (**Fig. 3D**). Unlike salmon, increased temperature did not induce maternal-effect sterility in offspring of mutant females. Low levels of fertility defects were observed at 32°C in both maternal-effect and paternal-effect crosses (**Fig. 3E-F**), indicating that they were not attributable to reduced maternal Dnd1 activity.

### CRISPR screen for additional in-frame mutations in zebrafish fails to produce maternal-effect sterility

Concurrently with our efforts to reproduce an equivalent L73Q *dnd1* salmon mutation in zebrafish we also conducted a CRISPR/Cas9 mutation screen with the aim of producing a maternal-effect sterility mutation with greater than 90% offspring sterility (**Fig. 2A** & **Fig. S2**). In the end we generated one hypomorphic allele (S82_I83insT), four null in-frame deletion alleles, in addition to two functionally silent, large deletions in the linker region between RRM2 and dsRBD (Δ62 and Δ83 amino acids) (**Fig. 2A** & **SI Table 2)**. The S82_I83insT allele is only a few residues away from L79 and this mutation likewise had a strong male sex bias (8/8) in mutants in trans with a null allele. Upon dissection of all 8 males one of these males was found to be sterile. Due to a lack of females, maternal-effect sterility could not be assessed. AlphaFold predictions suggest that S82_I83insT allele lengthens an existing helix compared to WT (**Fig. S2C).** Of note, no female zebrafish harboring a mutant in-frame allele in trans with a null allele was ever found to produce sterile offspring when crossed to a homozygous WT male (**Fig. 2A-B**).

### An adjacent *dnd1* missense mutation produces severe maternal-effect sterility in offspring of an F1 Atlantic salmon dam

To investigate whether severe maternal-effect sterility could be reproduced with an independently inherited *dnd1* missense allele, located in the Dnd1 RNA recognition motif (RRM) domain, we produced an F1 female salmon carrying an F74V substitution in trans with a null allele (F74V/−). F74V affects a highly conserved phenylalanine residue immediately adjacent to L73 (**Fig. 4A**), the residue altered in the Susie Q Crispant.

**Figure 4.**
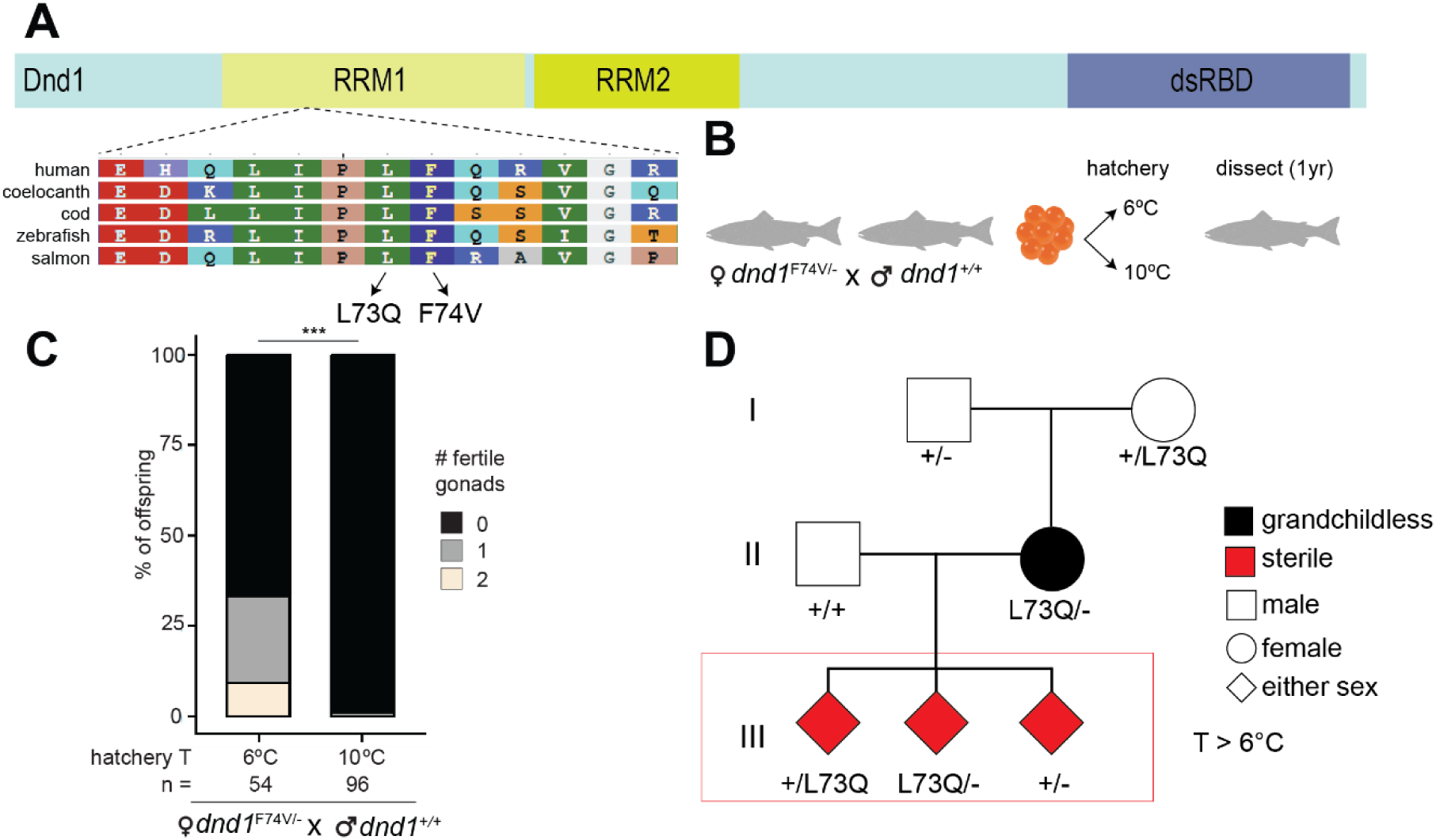
Model for gonad colonization in salmon and breeding scheme for grandchildless dams. (A) Dnd1 protein schematic with alignment showing highly conserved “LIPLF” residues in RRM1. Arrows denote missense mutations relevant to the current study, L73Q and F74V. (B) Experimental diagram for *dnd1^F74V/-^* dam outcrossing to WT sire. (C) Bar graph displaying percentage of offspring with number of fertile gonads separated by embryonic incubation temperature. A Fisher–Freeman–Halton exact test revealed a highly significant difference between the two temperature trials, *P* < 0.0001 (D) Schematic for producing grandchildless dams. Allele L73Q is shown, but F74V and likely other missense mutations in conserved regions of RRM1 could be used to the same effect. Maternal-effect sterility affects all offspring regardless of zygotic genotype. Note generations I and II should be incubated at 4-6°C during embryonic development to avoid unintentional sterility. The genetics of the male crossed to the grandchildless dam are irrelevant and can be used to improve the genetic score of the offspring.

The F74V allele originated from a third F0 crispant female, named Vivian (**Fig. S4A)** generated in the same injection batch as Susie Q and Jane. Sequencing of maternally deposited *dnd1* transcripts from this founder revealed three distinct sequence profiles among individual eggs, including eggs containing only F74V transcripts (**Fig. S4B**). This female was crossed with an F0 crispant male carrying a *dnd1* null allele (sire: 410 **Fig. S1C-D**), producing a F1 *dnd1*^F74V/−^ female. This F1 female was crossed with a *dnd1^+/+^* male, and resulting embryos were incubated at either 6°C or 10°C. At approximately one year of age, the offspring were dissected and fertility phenotypes were assessed (**Fig. 4B**). At 6°C, 67% of the offspring lacked germ cells and were sterile (36/54), while 24% developed as 1-G (13/54) and 9% developed bilateral gonads (5/54). At 10°C, 99% of the offspring lacked germ cells and were sterile (95/96), with one individual harboring one single gonad with germ cells. No, bilaterally fertile offspring were recovered at 10°C. The distribution of gonadal phenotypes differed significantly between temperatures (**Fig. 4C**, two-sided Fisher–Freeman–Halton exact test, *P* < 0.0001). Thus, severe maternal-effect sterility was reproduced using an independently inherited *dnd1* missense allele in a conventionally bred F1 female, with penetrance further increased by elevated incubation temperature.

## Discussion

In this study, we demonstrate that various maternal *dnd1* allelic combinations can cause severe offspring sterility in Atlantic salmon, despite the mothers themselves remaining fertile. This maternal-effect phenotype is strongly exacerbated by elevated incubation temperatures. Our corresponding work in zebrafish reveals no such predisposition towards maternal-effect sterility in this species. Our findings reveal an unexpected sensitivity of germline development to maternal *dnd1* dysfunction in Atlantic salmon, with important implications for vertebrate reproductive biology and the development of sterility strategies for aquaculture.

### *Dnd1* Genotypes and Maternal-effect Sterility in Atlantic Salmon

Two distinct RRM missense alleles, *dnd1*^L73Q^ and *dnd1*^F74V^, each in trans with a null allele, produced severe maternal-effect sterility despite the dams themselves remaining fertile. Importantly, the phenotype was observed in both an F0 mosaic founder and a conventionally bred F1 female, strengthening the genetic evidence that compromised maternal Dnd1 function, rather than F0 mosaicism, underlies offspring sterility.

In zebrafish, depletion of Dnd1 disrupts PGC migration and survival (Weidinger et al., 2003), while work in Nile tilapia and rainbow trout demonstrate that maternally supplied *dnd1* transcripts initially support germ cell development in zygotic *dnd1* null offspring but these progressively lose their germ cells during subsequent development (Fujihara et al., 2022; Xu et al., 2024). While these studies demonstrate the ability of maternal Dnd1 to support early germline development in *dnd1* homozygous null offspring, our findings in contrast reveal a distinct maternal-effect phenotype in which fertile females carrying partially functional *dnd1* allelic combinations produce predominantly sterile offspring even when the offspring harbor functional *dnd1* alleles.

Beyond these severe missense/null genotypes, two independent experiments involving *dnd1*^+/−^ dams also revealed unexpected offspring sterility and unilateral gonadal development. These observations suggest that even partial disruption of maternal *dnd1* function can compromise offspring germline development in Atlantic salmon. Interestingly, an ENU mutagenesis screen in medaka identified several unmapped mutations associated with reduced primordial germ cell numbers in offspring of heterozygous females (Sasado et al., 2004). Although the underlying genetic mechanisms remain unknown, these findings suggest that even partial disruption of maternal germline function can compromise PGC development in offspring.

### Temperature Modulates Maternal-Effect Sterility in Salmon

Increasing incubation temperature progressively increased the frequency of sterile and unilateral offspring from a *dnd1*^+/−^ mother (**Fig. 3A–C**). Similarly, offspring sterility from an F1 *dnd1*^F74V/−^ dam increased from 67% at 6°C to 99% at 10°C (**Fig. 4C**). Although elevated temperatures have previously been associated with germ cell depletion and sterility in teleosts (Jin et al., 2019; Strüssmann et al., 1998; Yamamoto et al., 2024) our findings demonstrate that temperature can also exacerbate sterility associated with maternal *dnd1* dysfunction. Whether this sensitivity reflects altered stability of either maternal *dnd1* transcripts or Dnd1 protein, or increased germ cell attrition, remains unknown.

### Hypomorphic *dnd1* alleles in zebrafish impair zygotic fertility, but do not confer maternal-effect sterility on offspring

To investigate whether the maternal requirement for Dnd1 is conserved across teleosts, we examined the phenotypic consequences of corresponding *dnd1* mutations in zebrafish. Unlike Atlantic salmon, zebrafish mothers carrying the equivalent L79Q allele in trans with a null allele produced all fertile offspring, demonstrating that this allelic combination is insufficient to induce maternal-effect sterility in zebrafish (**Fig. 2B**). Importantly, however, L79Q is not functionally silent. *Dnd1*^L79Q/-^ zebrafish exhibited strong male sex bias (**Fig. 2E**) and increased zygotic sterility, phenotypes consistent with reduced germ cell number and therefore partial loss of Dnd1 function (Houwing et al., 2007; Siegfried and Nüsslein-Volhard, 2008). A nearby single-amino-acid insertion, S82_I83insT, produced a similar, although less extensively characterized, phenotype (**Fig. 2F)**. Together, these observations support classification of both variants as hypomorphic alleles acting zygotically but not maternally during sex determination and later germ cell survival.

The strong effects of in-frame deletions within RRM1 in both salmon and zebrafish, are consistent with the central role of this domain in Dnd1. Structural studies identify RRM1 as the principal RNA-binding platform, with RRM2 cooperatively stabilizing recognition of AU-rich targets (Duszczyk et al., 2022; Gupta et al., 2026; Suzawa et al., 2025); mutations disrupting RRM1 have previously been associated with loss of Dnd1 function and germ cell development (Duszczyk et al., 2022; Slanchev et al., 2009). Most small in-frame RRM1 mutations recovered in our screen similarly resulted in sterility (**SI Table 2**). In contrast, the L79Q substitution and nearby S82_I83insT alleles are not directly adjacent to required residues for RNA recognition and had minimal changes to protein tertiary structure as modeled by AlphaFold (**Fig. S2B-C**). In addition, deletion of 62 and 83 amino acids from the linker between RRM2 and the dsRBD, produced no detectable zygotic or maternal-effect fertility phenotypes, indicating that this region tolerates substantial structural variation. Together, these findings support the hypomorphic nature of the L73Q/L79Q substitutions while revealing substantial differences in the sensitivity of salmon and zebrafish germline development to maternal *dnd1* dysfunction.

### PGC Development and Gonadal Outcomes in Atlantic Salmon

While PGC development is broadly conserved between zebrafish and Atlantic salmon, the timing of germline proliferation and differentiation differs dramatically between these species. Zebrafish establish a relatively stable population of approximately 30 PGCs during embryogenesis that remains largely quiescent into late larval development (Tzung et al., 2015; Ye et al., 2019). In contrast, salmon PGCs number approximately 30 by the eyed stage but begin proliferating and differentiating around hatching (Fujihara et al., 2022; Nagasawa et al., 2013; Yano et al., 2012). Thus, while both species specify PGCs early in development, Atlantic salmon GCs begin proliferating much earlier before hatching, whereas zebrafish PGC numbers remain unchanged far later into development. These differences may contribute to the contrasting sensitivity to maternal *dnd1* dysfunction observed between the species in this study. Against this developmental background, our findings suggest that germline development in Atlantic salmon is particularly sensitive to maternal *dnd1* genotype and incubation temperature. Females carrying hypomorphic *dnd1* alleles in trans with a null allele produced predominantly sterile offspring, while even *dnd1*^+/−^ mothers produced varying amounts of offspring with unilateral or complete germline loss. Elevated temperatures exacerbated these defects, whereas offspring from a *dnd1*^+/−^ mother exhibited nearly normal bilateral gonadal development at 4°C.

The recurring occurrence of 1-G (germ cells in only one of the gonads) suggests that germline establishment or maintenance can succeed on one side while failing on the other (**Fig. 1D–E**; **Fig. 3C**; **Fig. 4C**). However, several clutches contained fewer 1-G offspring than expected under a model of independent bilateral germline establishment, suggesting that both gonadal regions are influenced by shared developmental constraints within a given fish. We propose that successful bilateral germline development depends on a critical threshold of maternal Dnd1-dependent PGC abundance or developmental competence, with reduced maternal Dnd1 function and elevated temperatures increasing the likelihood of falling below this threshold. Previous studies in zebrafish have demonstrated that Dnd1 depletion disrupts PGC migration and maintenance of germ cell identity, suggesting that impaired developmental competence, rather than reduced initial PGC specification alone, may contribute to this vulnerability(Gross-Thebing et al., 2017; Tarbashevich et al., 2026; Weidinger et al., 2003). Under this model, variation in the number of competent PGCs could produce bilateral, unilateral, or complete germline loss.

Although our observations are limited to later gonadal phenotypes and cannot distinguish between failed PGC specification and gonad colonization or later germ cell loss, this model provides a testable hypothesis linking *dnd1* maternal genotype, temperature sensitivity, and the spectrum of gonadal outcomes observed in this work. Quantifying and tracking PGCs during early development in embryos from various maternal genotypes and incubation temperatures could determine whether variation in early germ cell abundance, migration, or maintenance predicts subsequent bilateral, unilateral, or complete germline loss.

### Implications for Aquaculture Biocontainment

Beyond their implications for germline development, these findings offer a potential strategy for genetic biocontainment in Atlantic salmon aquaculture (**Fig. 4C**). Fertile dams carrying two distinct hypomorphic *dnd1* alleles, each in trans with a null allele, produced high levels of offspring sterility, exceeding 90% in one genotype and reaching 99% in the other following elevated-temperature incubation. The maternal-effect nature of this phenotype enables the production of sterile offspring from conventionally bred fertile dams without direct manipulation of production embryos. Combining specific maternal *dnd1* genotypes with optimized incubation temperatures offers a promising strategy for large-scale production of sterile Atlantic salmon, although further validation is needed to establish reproducibility and commercial applicability.

### Limitations of the current study

Several limitations remain. The mechanism underlying temperature-dependent sterility is unresolved, including whether elevated temperatures alter maternal *dnd1* stability or increase germ cell attrition. Further molecular and functional studies are also needed to establish how the L73Q and F74V substitutions impair Dnd1 activity and why these alleles permit maternal fertility while compromising germline development in offspring. Finally, the long generation time of Atlantic salmon (3–4 years) has limited the number of mutant dams available for study. In particular, replication in additional conventionally generated *dnd1*^L73Q/−^ females would further strengthen the genetic evidence for this maternal-effect phenotype.

In conclusion, our study reveals a previously unrecognized susceptibility to maternal-effect sterility in Atlantic salmon as a consequence of missense mutations in *dnd1*. The resulting high-penetrant sterility in the offspring which is further exacerbated by elevated incubation temperatures offers a promising avenue for large-scale production of sterile salmon in aquaculture. In addition, the striking differences in maternal-effect phenotypes between Atlantic salmon and zebrafish highlight the risk of over-reliance on established model organisms for understanding fundamental germ cell biology in diverse species.

## Materials and Methods

### Preparation of salmon zygotes

Salmon eggs and sperm were obtained from Aquagen (Trondheim, Norway). These were sent overnight to Matre Aquaculture station, Norway. Eggs were subsequently fertilized with sperm in fresh water (6–8 °C) containing 0.5 mM reduced glutathione as described earlier for rainbow trout (Yoshizaki et al., 2000). After fertilization, embryos were incubated 2–3 hours at 6–8 °C until the first cell was visible.

### Preparation of CRISPR sgRNA and dnd1 RNA in salmon

Guide RNAs targeting *dnd1* were cloned into pT7-gRNA vectors and synthesized by in vitro transcription using the MEGAscript T7 kit (Ambion), followed by purification with the mirVana miRNA Isolation Kit (Ambion). Cas9 mRNA was transcribed from the pTST3-nCas9n plasmid (Jao et al., 2013; Addgene #46757) using the mMessage mMachine T3 kit (Ambion) after plasmid linearization with XbaI (NEB). Full-length salmon *dnd1* cDNA was PCR amplified from ovary RNA using a T7-tagged forward primer, sequence verified and transcribed in vitro using the T7 ARCA mRNA kit (NEB).

### Micro-injection of CRISPR sgRNA and dnd1 RNA into zygotes to create the F0 dnd1 salmon crispant founders

On 10.11.2017, newly fertilized embryos (Aquagen), were micro-injected with a mix containing 50 ng/µl gRNA, 100 ng/µl mRNA for *dnd1* (batch 1) and 300ng/ul (batch 2) and 150 ng/µl Cas9 mRNA in MilliQ H2O using the picospritzer III (Parker Automation, UK) and needles from Narishige (Japan). Injected ∼2000 newly fertilized eggs per batch (1 and 2).

### Rearing of F0 crispants, F1 and F2 generations of Atlantic salmon

In 2017, following microinjection, F0 crispant embryos were incubated at 6°C until first feeding (700 degree-days), after which the fish were transferred to freshwater tanks maintained at 13°C under continuous light. Subsequent generations (2021, 2024/2025) were subjected to the same rearing conditions following crossing, except for the F2 generation, for which hatchery incubation temperatures varied among experimental groups (4, 6, 8, or 10°C), depending on the F1 parental cross. All juveniles, regardless of year class or generation, were subsequently reared under standard husbandry conditions at ambient temperatures and under a natural photoperiod. At approximately one year of age, fish were transferred from freshwater to brackish water and subsequently returned to freshwater a few months before breeding. In the F0 generation, high-resolution melting analysis (HRMA) was used to screen for dnd1 mutagenesis. Approximately 24% of the fish exhibited high levels of mutagenesis, and only these individuals (n = 312) were retained for further study. Both F0 and F1 fish were PIT-tagged and fin-clipped at approximately one year of age to enable individual identification, genotyping, and traceability throughout their lifespan. In contrast, F2 fish were genotyped post mortem. Both F0 and F1 fish were reared to sexual maturity and bred at 4-5 years of age. However, only F0 fish were exposed to a six-week period at 16°C under continuous light to promote male maturation before transfer to broodstock tanks; F1 fish did not receive this treatment. The F2 generation has so far been reared to one year of age.

### Genotyping F1 Salmon (Sanger, MiSeq, and microsatellite analysis)

Genomic DNA was extracted from fin clips using DNeasy Blood & Tissue kit (Qiagen). F1 salmon were genotyped using both Sanger sequencing and MiSeq sequencing. For Sanger sequencing, PCR products were purified and subjected to unidirectional Sanger sequencing using the amplification primers. Sequence chromatograms were analyzed in Geneious Prime v25.0.3). Amplicons spanning the *dnd1* target site were indexed by PCR and pooled for sequencing on an Illumina MiSeq platform (2 × 300 bp paired-end reads) following previously published methods (Güralp et al., 2020). Sequence reads were analyzed using an in-house bioinformatics workflow to determine individual genotypes, and inspected in Geneious Prime v25.0.3). Sanger sequencing and MiSeq primers are listed in **SI Table 3**. Parentage assignment was performed by microsatellite genotyping at the Population Genetics Group, Institute of Marine Research (Bergen, Norway), following standard Atlantic salmon parentage assignment procedures (Norris et al., 2000; Quintela et al., 2016).

### Histological analysis

Histological processing of gonads was performed as previously described (Güralp et al., 2020). Sections were stained with hematoxylin-eosin and imaged using a NanoZoomer S60 digital slide scanner (Hamamatsu).

### qPCR on testes in salmon

RNA was extracted from one-year-old salmon testes and cDNA synthesized following previously described protocols (Güralp et al., 2020). Primers and probes were as previously described (Wargelius et al., 2016) with the exception of primers and probe for *gsdf* described here (Kleppe et al., 2020). Relative gene expression was quantified using the comparative 2^-ΔΔCT^ method on a per-plate basis, with elongation factor 1-alpha (*elf1a*) used as the reference gene. Mean Ct values of technical duplicates were used for *elf1a* and *gsdf*. Because *ddx4* expression was used as a sensitive marker of residual germ cells, the lowest Ct value from duplicate reactions was used for downstream analyses. For *ddx4*, the calibrator sample was defined as the sample with the lowest ΔCt value (*ddx4* − *elf1a*) and a standard deviation <1.0 among technical replicates.

### Evaluation of fertility phenotypes in salmon

Fertility phenotypes were assessed using gross gonadal morphology or qPCR depending on developmental stage and sex. In Atlantic salmon one year and older, fertile and sterile ovaries are readily distinguishable by the naked eye. Fertile ovaries develop into large orange lobes, whereas sterile ovaries consist of a thin translucent strand of tissue (**Fig. S1E** & **3B**), consistent with previous descriptions of germ cell-free *dnd1* knockout salmon (Güralp et al., 2020; Wargelius et al., 2016). In contrast, immature testes are morphologically indistinguishable from sterile testes (**Fig. S1E**). Therefore, testes were dissected and analyzed by qPCR using *ddx4* as a germ cell marker and *gsdf* as a gonadal somatic cell marker to determine fertility status and to confirm correct tissue (**Fig. S1F**). Gonads were classified as fertile (two developed gonads), unilateral gonadal development (1-G), or sterile (absence of fertile gonadal tissue). Genetic sex was determined by sdy genotyping using qPCR to distinguish males from females, following established protocols (Andersson et al., 2024).

### Incubation temperature trials in salmon

In 2024, F2 embryos generated by crossing a *dnd1^+/-^* dam with a *dnd1^+/+^* sire, along with embryos from a reciprocal control cross, were incubated at 4°C, 6°C, or 8°C until first feeding (700 degree-days). Thereafter, all groups were maintained at 13°C under continuous light. At approximately one year of age, the fish were euthanized using Finquel, followed by dissection and imaging of the gonads. The same procedure was repeated the following year but using a dam with the *dnd1^F74V/-^* genotype. In this experiment, embryos were incubated at only 6°C or 10°C until first feeding (700 degree-days). Ovaries were evaluated by eye whereas individual testes were dissected and stored in RNAlater before qPCR was run to determine presence of GCs. The same protocol was used for the experiment to test temperature effects on the gonadal development of offspring from the *dnd1*^F74V/-^ dam crossed to a *dnd1*^+/+^ sire. These embryos were incubated at either 6°C or 10°C until first feeding. Genetic sex was determined by sdy genotyping using qPCR to distinguish males from females, following established protocols (Andersson et al., 2024).

### Zebrafish L79Q allele Cas9 mediated HDR

An ssODN (IDT) with asymmetric homology arms (30bp and 60bp) following (Richardson et al., 2016) was used along with a gRNA (IDT) and spCas9 (IDT) (**Fig S2**). The following injection mix was used: 1.5 µl KCl (1 M), 1.5 µl Z-dnd-Q-sgRNA (10 µM), 0.9 µl ssODN (10µM) 0.5 µl Phenol red, and 1.5 µl spCas9 protein (1.66 µg/µl). 500 pl to 1 nl were injected into the embryos. 113 adult animals were raised from ∼200 injected embryos. Of these two resulting fish were found to have the correct L79Q Cas9-mediated HDR insertion. Because most *dnd1* crispant animals were sterile, crispant animals were initially screened by group crosses with resulting fertilized F1 embryos pooled together and sequenced on a MiSeq (primers: Z-Q-msq-A). Upon identification of groups with the L79Q substitution sperm was subsequently sampled from males and sequenced using Sanger sequencing (primers: Z-dnd-B) to identify mutant males. MiSeq and Sanger sequencing primers listed in **SI Table 3**.

### Zebrafish CRISPR/Cas9 mutagenesis screen

CRISPR/Cas9 mutagenesis was performed to generate diverse *dnd1* in-frame mutations. Guide RNAs (groups A, B, C, F, and Q) were designed using CHOPCHOP (Labun et al., 2019) and injected with recombinant Cas9 protein (IDT) into one-cell embryos. Injection mixtures contained 1.5 µL KCl (1 M), 1.5 µL total sgRNA (10 µM), 0.5 µL phenol red, and 1.5 µL Cas9 protein (1.67 µg/µL); 1–2 nL was injected per embryo. Guide RNA sequences and PCR primers are provided in **SI Table 3**.

Founder fish were screened by Sanger sequencing of PCR products amplified from sperm or offspring embryos following outcrossing to wild-type fish. Mosaic founders were resolved by sequencing multiple offspring to identify individual alleles. Mutations were analyzed using Geneious Prime (v2025.0.3), TIDE (Brinkman et al., 2014), ICE (Conant et al., 2022), and Poly Peak Parser (Hill et al., 2014). Recovered alleles are listed in **SI Table 2**.

### Visualization of PGCs with GFP-nos1-3′UTR

One-cell embryos were injected with GFP-nos1-3′UTR mRNA (Köprunner et al., 2001) (50 ng/µL). At 27 hpf embryos were mounted in 0.8% low-melt agarose and imaged using a Nikon AZ100 confocal microscope.

### Evaluation of fertility phenotypes in zebrafish

Only sexually mature zebrafish (>20 mm standard length and >2 months of age) were assessed. Fish were euthanized by immersion in an ice bath and dissected ventral side up to expose the gonads. Gonads were examined by gross morphology under an Olympus SZX10 stereomicroscope and imaged using an Olympus U-TV0.63XC camera. Mature ovaries containing developing oocytes and sperm-filled testes were readily distinguishable from sterile gonads (**Fig. 2C and Fig. 3E**). Gonadal phenotypes were classified as fertile (two developed gonads), unilateral gonadal development (1-G; a single developed gonad), or sterile (no discernible fertile gonadal tissue). Because severe germ cell depletion promotes male development in zebrafish, abnormal fertility phenotypes were observed almost exclusively in males in this study.

### Incubation temperature trials in zebrafish

Within 15 min of spawning, embryos were transferred to 90-mm Petri dishes containing 25 mL of E3 medium and incubated at 34°C, 32°C, 28.5°C, or 22°C under a 14-h light/10-h dark photoperiod. Embryos in the 22°C treatment were maintained outside the incubator under the same photoperiod. Larvae remained at their respective treatment temperatures until the onset of first feeding, which occurred at different developmental times depending on incubation temperature. At the onset of feeding, all larvae were transferred to a recirculating system maintained at 28.5°C and reared under standard conditions until adulthood. Gonadal phenotypes were assessed only in fish exceeding 20 mm standard length (SL) to ensure analysis of sexually mature animals.

### Statistical Analyses

Chi-squared (χ²) tests were used to compare categorical data with more than two possible outcomes (e.g., fertile,1-G, and sterile). Fisher’s exact tests were used for comparisons involving two categorical outcomes (e.g., fertile versus sterile). Cochran-Armitage trend tests were performed to assess ordered trends in reproductive phenotypes across incubation temperatures in Atlantic salmon and to evaluate trends in male sex bias associated with decreasing Dnd1 activity among zebrafish genotypes. Exact binomial tests were used to determine whether 1-G development occurred preferentially on the left or right side in Atlantic salmon. All statistical analyses were performed in R (2023.06.2+561).

## Acknowledgements

We thank Krasimir Slanchev for valuable advice, guidance, and plasmids, and for his contributions as a collaborator in the Research Council of Norway-funded SALSTER project; SALSTER members for feedback throughout the study; AquaGen AS and Mowi AS for providing Atlantic salmon eggs; Bjørnar Skjold and other members of the zebrafish laboratory for zebrafish care; colleagues at IMR-Matre for salmon care; members of the Reproduction and Development group at IMR, especially Eva Andersson, for valuable insights and critiques; and Anne Torsvik for invaluable assistance with histological sample processing. This work was supported by the Research Council of Norway projects: SALSTER (336213), VIRGIN SALMON (267478) and SALMOSTERILE (221648).

## Competing Interest Statement

The authors declare no competing interests.

All data supporting the findings of this study are included in the article and its Supporting Information.

## References

Andersson, E., Schulz, R.W., Almeida, F., Kleppe, L., Skaftnesmo, K.O., Kjærner-Semb, E., Crespo, D., Fjelldal, P.G., Hansen, T.J., Norberg, B., Edvardsen, R.B., Wargelius, A., 2024. Loss of Fshr Prevents Testicular Maturation in Atlantic Salmon (Salmo salar L.). Endocrinology 165, bqae013. 10.1210/endocr/bqae013

Bolstad, G.H., Karlsson, S., Hagen, I.J., Fiske, P., Urdal, K., Sægrov, H., Florø-Larsen, B., Sollien, V.P., Østborg, G., Diserud, O.H., Jensen, A.J., Hindar, K., 2021. Introgression from farmed escapees affects the full life cycle of wild Atlantic salmon. Sci. Adv. 7, eabj3397. 10.1126/sciadv.abj3397

Bourret, V., O’Reilly, P.T., Carr, J.W., Berg, P.R., Bernatchez, L., 2011. Temporal change in genetic integrity suggests loss of local adaptation in a wild Atlantic salmon (Salmo salar) population following introgression by farmed escapees. Heredity 106, 500–510. 10.1038/hdy.2010.165

Brinkman, E.K., Chen, T., Amendola, M., van Steensel, B., 2014. Easy quantitative assessment of genome editing by sequence trace decomposition. Nucleic Acids Res. 42, e168. 10.1093/nar/gku936

Chu, W.-K., Huang, S.-C., Chang, C.-F., Wu, J.-L., Gong, H.-Y., 2025. Migration of primordial germ cells and their relationship of PGCs with sex development in transgenic germline-specific fluorescent freshwater angelfish (Pterophyllum scalare). Sci. Rep. 15, 1308. 10.1038/s41598-025-85480-7

Conant, D., Hsiau, T., Rossi, N., Oki, J., Maures, T., Waite, K., Yang, J., Joshi, S., Kelso, R., Holden, K., Enzmann, B.L., Stoner, R., 2022. Inference of CRISPR Edits from Sanger Trace Data. CRISPR J. 5, 123–130. 10.1089/crispr.2021.0113

Consorte, A., Michowicz, J., Carey, F., Möckel, M.M., El Sherif, Y., Wittkopp, N., Ketting, R.F., 2026. Tdrd6a and Tdrd6b are required together for germ plasm formation. Development 153, dev204545.

Draper, B.W., McCallum, C.M., Moens, C.B., 2007. *nanos1* is required to maintain oocyte production in adult zebrafish. Dev. Biol. 305, 589–598. 10.1016/j.ydbio.2007.03.007

Duszczyk, M.M., Wischnewski, H., Kazeeva, T., Arora, R., Loughlin, F.E., von Schroetter, C., Pradère, U., Hall, J., Ciaudo, C., Allain, F.H.-T., 2022. The solution structure of Dead End bound to AU-rich RNA reveals an unusual mode of tandem RRM-RNA recognition required for mRNA regulation. Nat. Commun. 13, 5892.

Fujihara, R., Katayama, N., Sadaie, S., Miwa, M., Sanchez Matias, G.A., Ichida, K., Fujii, W., Naito, K., Hayashi, M., Yoshizaki, G., 2022. Production of Germ Cell-Less Rainbow Trout by dead end Gene Knockout and their Use as Recipients for Germ Cell Transplantation. Mar. Biotechnol. 24, 417–429. 10.1007/s10126-022-10128-w

Gross-Thebing, T., Yigit, S., Pfeiffer, J., Reichman-Fried, M., Bandemer, J., Ruckert, C., Rathmer, C., Goudarzi, M., Stehling, M., Tarbashevich, K., Seggewiss, J., Raz, E., 2017. The Vertebrate Protein Dead End Maintains Primordial Germ Cell Fate by Inhibiting Somatic Differentiation. Dev. Cell 43, 704–715.e5. 10.1016/j.devcel.2017.11.019

Gupta, A., Basaran, A.M., Ophaus, M., Madiwale, S., Stehling, M., Reichman-Fried, M., Tarbashevich, K., Raz, E., 2026. A Nanos3-containing protein complex can activate RNA translation in primordial germ cells in vivo. EMBO Rep. 27, 3078–3098. 10.1038/s44319-026-00781-w

Güralp, H., Skaftnesmo, K.O., Kjærner-Semb, E., Straume, A.H., Kleppe, L., Schulz, R.W., Edvardsen, R.B., Wargelius, A., 2020. Rescue of germ cells in dnd crispant embryos opens the possibility to produce inherited sterility in Atlantic salmon. Sci. Rep. 10, 18042.

Hill, J.T., Demarest, B.L., Bisgrove, B.W., Su, Y.-C., Smith, M., Yost, H.J., 2014. Poly peak parser: Method and software for identification of unknown indels using sanger sequencing of polymerase chain reaction products. Dev. Dyn. 243, 1632–1636. 10.1002/dvdy.24183

Hong, N., Li, M., Yuan, Y., Wang, T., Yi, M., Xu, H., Zeng, H., Song, J., Hong, Y., 2016. Dnd Is a Critical Specifier of Primordial Germ Cells in the Medaka Fish. Stem Cell Rep. 6, 411–421. 10.1016/j.stemcr.2016.01.002

Houwing, S., Kamminga, L.M., Berezikov, E., Cronembold, D., Girard, A., van den Elst, H., Filippov, D.V., Blaser, H., Raz, E., Moens, C.B., 2007. A role for Piwi and piRNAs in germ cell maintenance and transposon silencing in Zebrafish. Cell 129, 69–82.

Jin, Y.H., Davie, A., Migaud, H., 2019. Temperature-induced testicular germ cell loss and recovery in Nile tilapia *Oreochromis niloticus*. Gen. Comp. Endocrinol. 283, 113227. 10.1016/j.ygcen.2019.113227

Karlsson, S., Diserud, O.H., Fiske, P., Hindar, K., Handling editor: W. Stewart Grant, 2016. Widespread genetic introgression of escaped farmed Atlantic salmon in wild salmon populations. ICES J. Mar. Sci. 73, 2488–2498. 10.1093/icesjms/fsw121

Kleppe, L., Edvardsen, R.B., Furmanek, T., Andersson, E., Skaftnesmo, K.O., Thyri Segafredo, F., Wargelius, A., 2020. Transcriptomic analysis of dead end knockout testis reveals germ cell and gonadal somatic factors in Atlantic salmon. BMC Genomics 21, 99. 10.1186/s12864-020-6513-4

Köprunner, M., Thisse, C., Thisse, B., Raz, E., 2001. A zebrafish nanos-related gene is essential for the development of primordial germ cells. Genes Dev. 15, 2877–2885. 10.1101/gad.212401

Labun, K., Montague, T.G., Krause, M., Torres Cleuren, Y.N., Tjeldnes, H., Valen, E., 2019. CHOPCHOP v3: expanding the CRISPR web toolbox beyond genome editing. Nucleic Acids Res. 47, W171–W174. 10.1093/nar/gkz365

McClure, C.A., Hammell, K.L., Moore, M., Dohoo, I.R., Burnley, H., 2007. Risk factors for early sexual maturation in Atlantic salmon in seawater farms in New Brunswick and Nova Scotia, Canada. Aquaculture 272, 370–379. 10.1016/j.aquaculture.2007.08.039

Mobley, K.B., Aykanat, T., Czorlich, Y., House, A., Kurko, J., Miettinen, A., Moustakas-Verho, J., Salgado, A., Sinclair-Waters, M., Verta, J.-P., Primmer, C.R., 2021. Maturation in Atlantic salmon (Salmo salar, Salmonidae): a synthesis of ecological, genetic, and molecular processes. Rev. Fish Biol. Fish. 31, 523–571. 10.1007/s11160-021-09656-w

Nagasawa, K., Fernandes, J.M., Yoshizaki, G., Miwa, M., Babiak, I., 2013. Identification and Migration of Primordial Germ Cells in Atlantic Salmon, Salmo salar: Characterization of Vasa, Dead End, and Lymphocyte Antigen 75 Genes. Mol. Reprod. Dev. 80, 118–131. 10.1002/mrd.22142

Niimi, Y., Imai, A., Nishimura, H., Yui, K., Kikuchi, A., Koike, H., Saga, Y., Suzuki, A., 2019. Essential role of mouse Dead end1 in the maintenance of spermatogonia. Dev. Biol. 445, 103–112. 10.1016/j.ydbio.2018.11.003

Nishimura, T., Fujimoto, T., 2025. Generation of primordial germ cell-like cells by two germ plasm components, dnd1 and nanos3, in medaka (Oryzias latipes). iScience 28. 10.1016/j.isci.2025.111977

Norris, A.T., Bradley, D.G., Cunningham, E.P., 2000. Parentage and relatedness determination in farmed Atlantic salmon (Salmo salar) using microsatellite markers. Aquaculture 182, 73–83.

Quintela, M., Wennevik, V., Sørvik, A.G.E., Skaala, Ø., Skilbrei, O.T., Urdal, K., Barlaup, B.T., Glover, K.A., 2016. Siblingship tests connect two seemingly independent farmed Atlantic salmon escape events. Aquac. Environ. Interact. 8, 497–509. 10.3354/aei00194

Richardson, C.D., Ray, G.J., DeWitt, M.A., Curie, G.L., Corn, J.E., 2016. Enhancing homology-directed genome editing by catalytically active and inactive CRISPR-Cas9 using asymmetric donor DNA. Nat. Biotechnol. 34, 339–344.

Sasado, T., Morinaga, C., Niwa, K., Shinomiya, A., Yasuoka, A., Suwa, H., Hirose, Y., Yoda, H., Henrich, T., Deguchi, T., Iwanami, N., Watanabe, T., Kunimatsu, S., Osakada, M., Okamoto, Y., Kota, Y., Yamanaka, T., Tanaka, M., Kondoh, H., Furutani-Seiki, M., 2004. Mutations affecting early distribution of primordial germ cells in Medaka (*Oryzias latipes*) embryo. Mech. Dev., Medaka 121, 817–828. 10.1016/j.mod.2004.03.022

Schupbach, T., Wieschaus, E., 1986. Germline autonomy of maternal-effect mutations altering the embryonic body pattern of *Drosophila*. Dev. Biol. 113, 443–448. 10.1016/0012-1606(86)90179-X

Siegfried, K.R., Nüsslein-Volhard, C., 2008. Germ line control of female sex determination in zebrafish. Dev. Biol. 324, 277–287.

Slanchev, K., Stebler, J., Goudarzi, M., Cojocaru, V., Weidinger, G., Raz, E., 2009. Control of Dead end localization and activity – Implications for the function of the protein in antagonizing miRNA function. Mech. Dev. 126, 270–277. 10.1016/j.mod.2008.10.006

Spurway, H., 1948. Genetics and cytology ofDrosophila subobscura. J. Genet. 49, 126–140. 10.1007/BF02986830

Strome, S., Updike, D., 2015. Specifying and protecting germ cell fate. Nat. Rev. Mol. Cell Biol. 16, 406–416.

Strüssmann, C.A., Saito, T., Takashima, F., 1998. Heat-induced Germ Cell Deficiency in the Teleosts *Odontesthes bonariensis* and *Patagonina hatcheri*. Comp. Biochem. Physiol. A. Mol. Integr. Physiol. 119, 637–644. 10.1016/S1095-6433(97)00477-7

Suzawa, M., Qiu, C., Polash, A.H., Yamaji, Misaki, Jacob, A.A., Horikawa, W., Farroha, E.M., Barua, M., Feng, X., Liu, C., Williams, J.G., Randazzo, D., Sartorelli, V., Valkov, E., Yamaji, Masashi, Hall, T.M.T., Hafner, M., 2025. The DND1–NANOS3 complex shapes the primordial germ cell transcriptome via a heptanucleotide sequence in mRNA 3′ UTRs. bioRxiv 2025.09.25.678639. 10.1101/2025.09.25.678639

Taranger, G.L., Svåsand, T., Kvamme, B.O., Kristiansen, T., Boxaspen, K.K., Asplin, L., Aure, J., Bannister, R., Bjørn, P.A., Dahle, G., 2012. Risikovurdering norsk fiskeoppdrett 2012. Fisk. Og Havet Særnr. 2.

Tarbashevich, K., Labbaf, Z., Ophaus, M., Schick, J., Kühl, L., Gross-Thebing, S., Reichman-Fried, M., Hoffmann, D., Stehling, M., Seggewiss, J., Ruckert, C., Kroll, J.B., Junker, J.P., Raz, E., 2026. Cell-autonomous control coupled with tissue context regulates the cessation of migration at the site of organ development. Development 153, dev205271. 10.1242/dev.205271

Tzung, K.-W., Goto, R., Saju, J.M., Sreenivasan, R., Saito, T., Arai, K., Yamaha, E., Hossain, M.S., Calvert, M.E.K., Orbán, L., 2015. Early Depletion of Primordial Germ Cells in Zebrafish Promotes Testis Formation. Stem Cell Rep. 4, 61–73. 10.1016/j.stemcr.2014.10.011

Wang, X., Zhu, J., Wang, H., Deng, W., Jiao, S., Wang, Y., He, M., Zhang, F., Liu, T., Hao, Y., 2023. Induced formation of primordial germ cells from zebrafish blastomeres by germplasm factors. Nat. Commun. 14, 7918.

Wargelius, A., Leininger, S., Skaftnesmo, K.O., Kleppe, L., Andersson, E., Taranger, G.L., Schulz, R.W., Edvardsen, R.B., 2016. Dnd knockout ablates germ cells and demonstrates germ cell independent sex differentiation in Atlantic salmon. Sci. Rep. 6, 21284.

Weidinger, G., Stebler, J., Slanchev, K., Dumstrei, K., Wise, C., Lovell-Badge, R., Thisse, C., Thisse, B., Raz, E., 2003. Dead end, a novel vertebrate germ plasm component, is required for zebrafish primordial germ cell migration and survival. Curr. Biol. 13, 1429– 1434.

Westerich, K.J., Tarbashevich, K., Schick, J., Gupta, A., Zhu, M., Hull, K., Romo, D., Zeuschner, D., Goudarzi, M., Gross-Thebing, T., Raz, E., 2023. Spatial organization and function of RNA molecules within phase-separated condensates are controlled by Dnd1. bioRxiv 2023.07.09.548244. 10.1101/2023.07.09.548244

Xu, Z., Zhuo, M., Xiao, H., Tao, W., Wang, D., 2024. Maternal *dnd1* is essential for migration and maintenance of PGCs in Nile tilapia at larval stage. Aquac. Rep. 38, 102319. 10.1016/j.aqrep.2024.102319

Yamamoto, Y., Hishikawa, D., Ono, F., 2024. Trpv4-mediated apoptosis of Leydig cells induced by high temperature regulates sperm development and motility in zebrafish. Commun. Biol. 7, 96. 10.1038/s42003-023-05740-y

Yano, A., Guyomard, R., Nicol, B., Jouanno, E., Quillet, E., Klopp, C., Cabau, C., Bouchez, O., Fostier, A., Guiguen, Y., 2012. An immune-related gene evolved into the master sex-determining gene in rainbow trout, Oncorhynchus mykiss. Curr. Biol. CB 22, 1423–1428. 10.1016/j.cub.2012.05.045

Ye, D., Zhu, L., Zhang, Q., Xiong, F., Wang, H., Wang, X., He, M., Zhu, Z., Sun, Y., 2019. Abundance of Early Embryonic Primordial Germ Cells Promotes Zebrafish Female Differentiation as Revealed by Lifetime Labeling of Germline. Mar. Biotechnol. N. Y. N 21, 217–228. 10.1007/s10126-019-09874-1

Youngren, K.K., Coveney, D., Peng, X., Bhattacharya, C., Schmidt, L.S., Nickerson, M.L., Lamb, B.T., Deng, J.M., Behringer, R.R., Capel, B., Rubin, E.M., Nadeau, J.H., Matin, A., 2005. The Ter mutation in the dead end gene causes germ cell loss and testicular germ cell tumours. Nature 435, 360–364. 10.1038/nature03595

Zhang, Y., Wang, J., Fang, H., Hu, S., Yang, B., Zhou, J., Grifone, R., Li, P., Lu, T., Wang, Z., Zhang, C., Huang, Y., Wu, D., Gong, Q., Shi, D.-L., Li, A., Shao, M., 2025. Rbm24a dictates mRNA recruitment for germ granule assembly in zebrafish. EMBO J. 44, 4. 10.1038/s44318-025-00442-z

