## Supplemental Information for "Maternal-effect *dnd1* variants induce high rates of offspring sterility in Atlantic salmon, with temperature-modulated penetrance"

**Marlen C. Rice et al.**

### Supplementary Figures

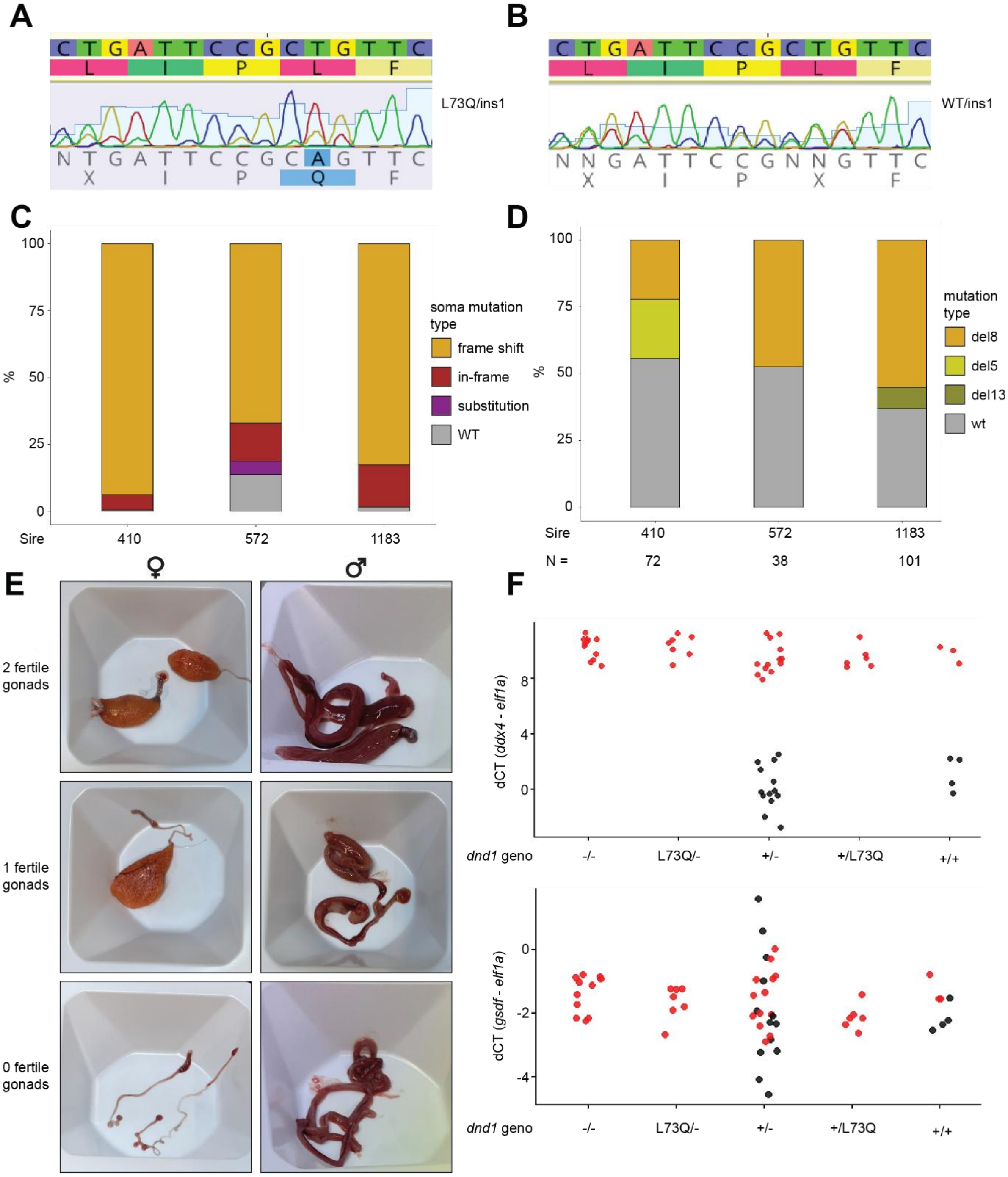

**Fig. S1 Salmon crispant germline makeup & fertility scoring diagram** (A) Sanger sequencing of cDNA synthesized from RNA from eggs from Susie Q. Note the glutamine (Q) substitution and absence of a WT trace. This is due to an adenine insertion inducing a frame shift. All eggs had the same Sanger sequencing trace (n=16). (B) Jane had a WT trace along with the same ins1 sequence as Susie Q in all eggs (n= 18). (C) mutations in soma (fin clip) of the salmon sires used in these experiments. Top ten most numerous mutations shown. (D) Alleles found in offspring of the three sires used in this cross. To ease comparisons only offspring with del8 or wt alleles were used in the experiments. (E) Diagram showing dissected gonads from 3yr old Atlantic salmon. Females were visually scored for presence/absence of a developing ovarian bulb. Note male fertility cannot be distinguished by gross testicular morphology in sterile vs immature males. (F) Dot plot of all Jane and Susie Q offspring combined showing dCT (*ddx4 - elf1a*) and dCT (*gsdf - elf1a*) values from individual testes. Separated by genotype. Red = sterile, black = fertile. Note: high dCT value corresponds to high *ddx4* CT value which corresponds to low *ddx4* expression.

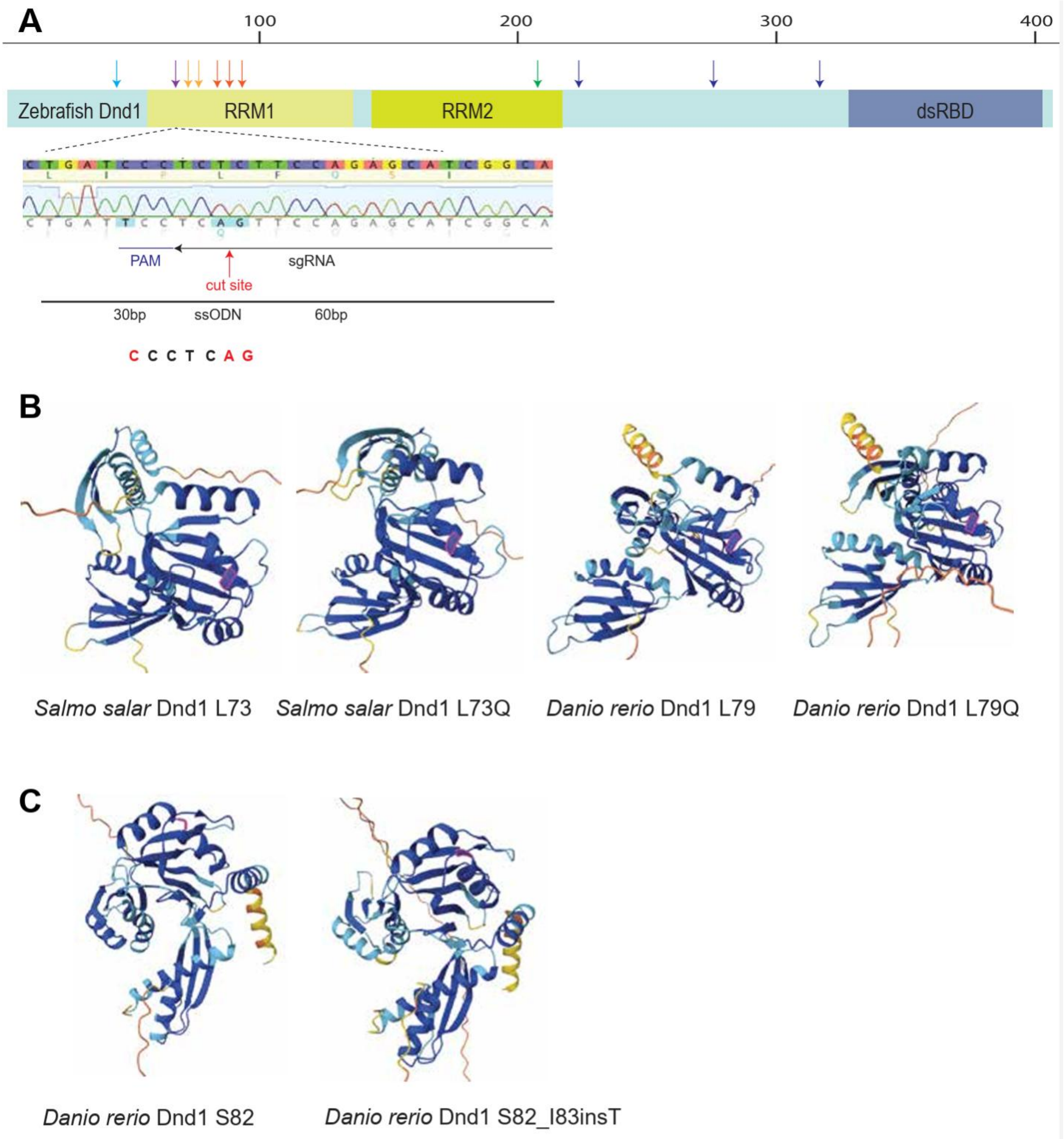

**Fig. S2. L79Q Cas9-mediated HDR in zebrafish dnd1 and AlphaFold 3 protein predictions** (A) Schematic for producing an equivalent Salmo salar dnd1 L73Q substitution in zebrafish L79Q. The allele was generated via Cas9-mediated HDR employing asymmetric homology arms in an ssODN containing 30 bp upstream of the cut site and 60 bp downstream. The ssODN sequence contained a silent mutation (isoleucine 77) ATC>ATT in order to disrupt the PAM site once integration had occurred. Different colored arrows represent different groups of sgRNAs co-injected designed to cut and produce multiple alleles. In-frame alleles were later screened via sperm samples of crispant males or embryos of crispant females. (B-C) AlphaFold 3 protein structure predictions for wildtype and mutant amino acid sequences.

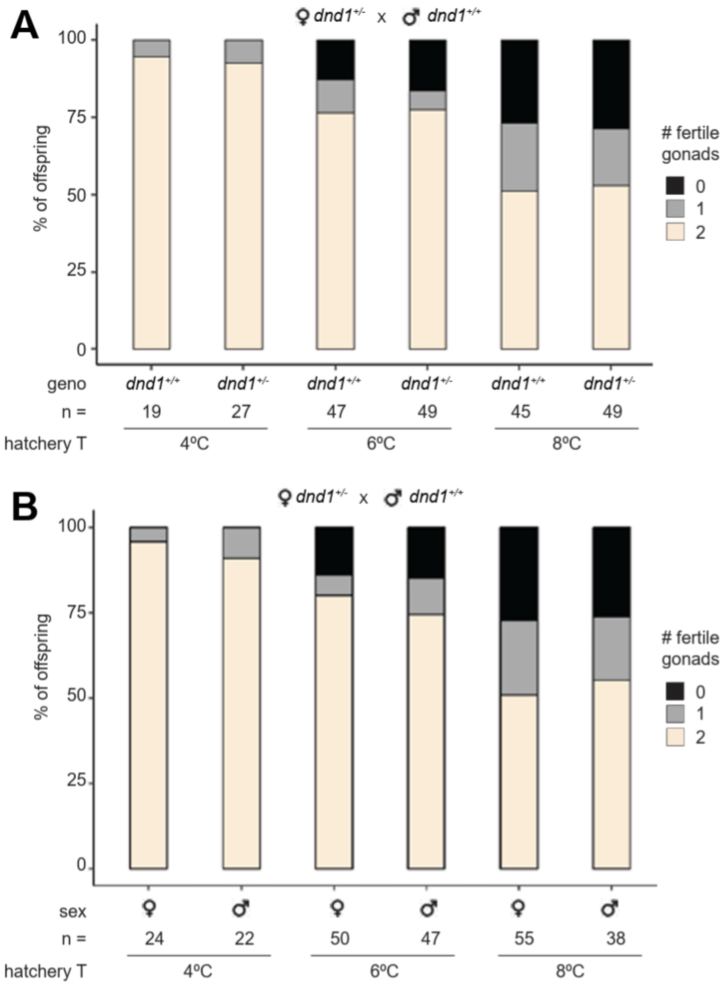

**Fig. S3 Fertility phenotype is independent of zygotic genotype and sex.** Fertility phenotype of salmon offspring from dnd1+/- dam. (A) Fertility phenotypes displayed by offspring genotype. (B) Fertility phenotypes displayed by sex.

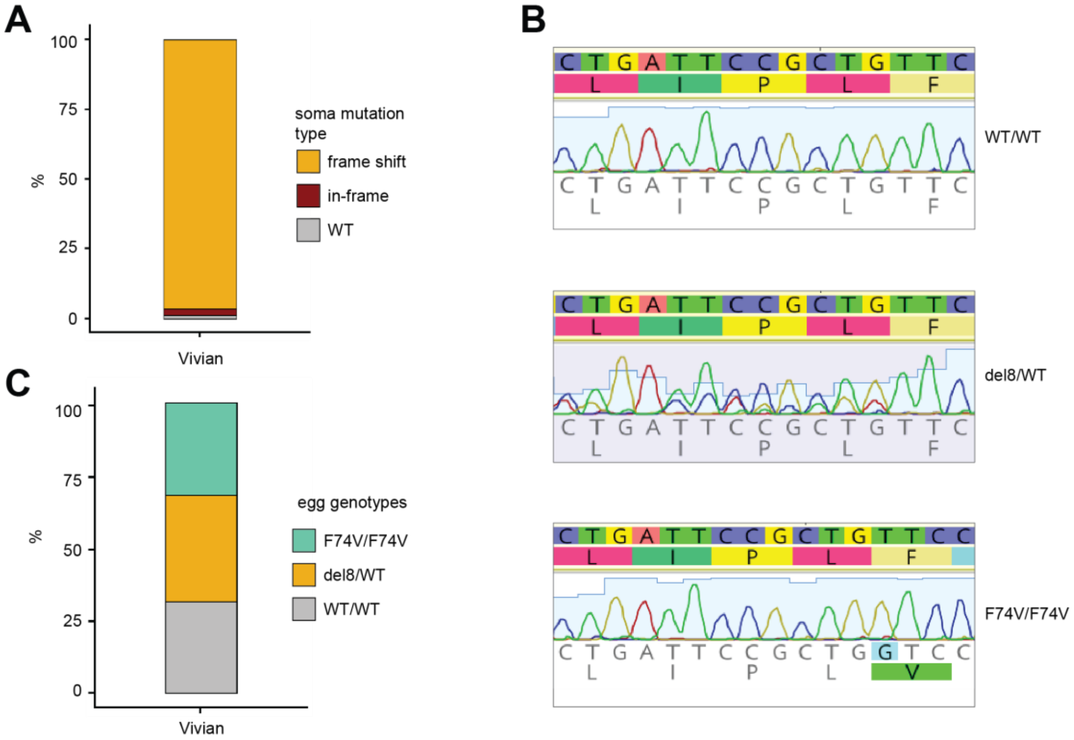

**Fig. S4 F74V Allele Origin.**
(A) Fin clip from Vivian, the source of the F74V, substitution. Top ten most numerous mutations shown. (B) Representative Sanger sequencing traces from cDNA extracted from individual eggs from Vivian. Three genotypes were uncovered. N = 20 eggs. (C) Percentages of the three genotypes recovered from Vivian’s eggs. N = 20).

### Supplementary Tables

#### SI Table 1 Offspring of Susie Q and Jane by sex, genotype, and fertility phenotype

| fish ID | Dam | sex | genotype | # of fert gonads |
|---|---|---|---|---|
| **1** | **Susie Q** | **F** | **+/L73Q** | **0** |
| **2** | **Jane** | **F** | **+/+** | **2** |
| **3** | **Susie Q** | **M** | **L73Q/-** | **0** |
| **4** | **Jane** | **M** | **+/+** | **0** |
| **5** | **Jane** | **M** | **+/-** | **2** |
| **6** | **Jane** | **M** | **+/+** | **1** |
| **7** | **Jane** | **M** | **+/-** | **2** |
| **8** | **Jane** | **M** | **+/-** | **2** |
| **9** | **Jane** | **M** | **+/-** | **2** |
| **10** | **Jane** | **M** | **+/-** | **2** |
| **11** | **Susie Q** | **F** | **-/-** | **0** |
| **12** | **Jane** | **M** | **+/-** | **0** |
| **13** | **Susie Q** | **F** | **L73Q/-** | **0** |
| **14** | **Susie Q** | **F** | **+/-** | **0** |

| | | | | |
|---|---|---|---|---|
| **15** | **Jane** | **M** | **+/+** | **1** |
| **16** | **Jane** | **M** | **+/-** | **0** |
| **17** | **Susie Q** | **F** | **-/-** | **0** |
| **18** | **Jane** | **F** | **+/+** | **2** |
| **19** | **Susie Q** | **M** | **-/-** | **0** |
| **20** | **Jane** | **M** | **+/+** | **2** |
| **21** | **Susie Q** | **M** | **L73Q/-** | **0** |
| **22** | **Jane** | **M** | **+/-** | **2** |
| **23** | **Jane** | **F** | **+/-** | **2** |
| **24** | **Jane** | **F** | **-/-** | **0** |
| **25** | **Jane** | **F** | **-/-** | **0** |
| **26** | **Jane** | **M** | **+/+** | **2** |
| **27** | **Susie Q** | **M** | **L73Q/-** | **0** |
| **28** | **Jane** | **F** | **+/-** | **0** |
| **29** | **Susie Q** | **M** | **+/-** | **0** |
| **30** | **Jane** | **F** | **-/-** | **0** |
| **31** | **Jane** | **M** | **+/-** | **1** |
| **32** | **Jane** | **F** | **-/-** | **0** |
| **33** | **Jane** | **F** | **+/+** | **1** |
| **34** | **Jane** | **F** | **+/-** | **2** |
| **35** | **Susie Q** | **M** | **L73Q/-** | **0** |
| **36** | **Jane** | **F** | **-/-** | **0** |
| **37** | **Jane** | **F** | **+/-** | **2** |
| **38** | **Susie Q** | **M** | **L73Q/-** | **0** |
| **39** | **Jane** | **F** | **+/+** | **2** |
| **40** | **Susie Q** | **M** | **-/-** | **0** |
| **41** | **Susie Q** | **F** | **L73Q/-** | **0** |
| **42** | **Susie Q** | **F** | **-/-** | **0** |
| **43** | **Susie Q** | **M** | **-/-** | **0** |
| **44** | **Jane** | **F** | **+/-** | **2** |
| **45** | **Jane** | **M** | **+/-** | **2** |
| **46** | **Susie Q** | **M** | **L73Q/-** | **0** |
| **47** | **Susie Q** | **M** | **-/-** | **0** |
| **48** | **Susie Q** | **M** | **-/-** | **0** |
| **49** | **Jane** | **F** | **+/-** | **2** |
| **50** | **Jane** | **F** | **-/-** | **0** |
| **51** | **Jane** | **F** | **+/+** | **1** |
| **53** | **Jane** | **M** | **+/-** | **0** |
| **54** | **Susie Q** | **F** | **+/-** | **0** |
| **55** | **Jane** | **F** | **+/+** | **2** |
| **56** | **Jane** | **F** | **+/-** | **2** |
| **57** | **Jane** | **F** | **+/-** | **1** |
| **58** | **Susie Q** | **M** | **+/L73Q** | **0** |
| **59** | **Jane** | **F** | **+/-** | **1** |
| **60** | **Jane** | **M** | **+/-** | **2** |
| **61** | **Jane** | **F** | **+/-** | **2** |

| | | | | |
|---|---|---|---|---|
| **62** | **Jane** | **F** | **+/+** | **2** |
| **63** | **Susie Q** | **M** | **+/-** | **0** |
| **64** | **Susie Q** | **M** | **+/L73Q** | **0** |
| **65** | **Susie Q** | **F** | **+/-** | **0** |
| **66** | **Susie Q** | **M** | **+/L73Q** | **0** |
| **67** | **Susie Q** | **F** | **+/-** | **0** |
| **68** | **Susie Q** | **F** | **+/-** | **0** |
| **69** | **Susie Q** | **F** | **+/-** | **0** |
| **70** | **Jane** | **M** | **-/-** | **0** |
| **71** | **Jane** | **F** | **+/+** | **2** |
| **72** | **Susie Q** | **M** | **+/-** | **0** |
| **73** | **Susie Q** | **F** | **+/L73Q** | **0** |
| **74** | **Susie Q** | **F** | **L73Q/-** | **0** |
| **75** | **Susie Q** | **M** | **+/-** | **0** |
| **76** | **Jane** | **F** | **+/-** | **0** |
| **77** | **Susie Q** | **M** | **+/-** | **0** |
| **78** | **Jane** | **F** | **+/-** | **0** |
| **73** | **Susie Q** | **M** | **+/L73Q** | **0** |
| **80** | **Jane** | **F** | **+/+** | **1** |
| **81** | **Susie Q** | **M** | **-/-** | **0** |
| **82** | **Jane** | **F** | **+/+** | **2** |
| **83** | **Jane** | **M** | **+/-** | **2** |
| **84** | **Jane** | **F** | **+/-** | **2** |
| **85** | **Susie Q** | **F** | **-/-** | **0** |
| **86** | **Susie Q** | **F** | **+/-** | **0** |
| **87** | **Susie Q** | **F** | **L73Q/-** | **1** |
| **88** | **Jane** | **F** | **+/-** | **2** |
| **89** | **Jane** | **F** | **+/-** | **2** |
| **90** | **Susie Q** | **M** | **+/-** | **0** |
| **91** | **Susie Q** | **F** | **+/-** | **0** |
| **92** | **Susie Q** | **F** | **L73Q/-** | **0** |
| **93** | **Susie Q** | **F** | **+/L73Q** | **0** |
| **94** | **Susie Q** | **M** | **+/-** | **0** |
| **95** | **Jane** | **F** | **+/-** | **2** |
| **96** | **Jane** | **M** | **+/+** | **1** |
| **97** | **Susie Q** | **M** | **+/L73Q** | **0** |
| **98** | **Jane** | **F** | **+/-** | **0** |
| **99** | **Jane** | **F** | **+/-** | **2** |
| **100** | **Susie Q** | **F** | **L73Q/-** | **0** |
| **101** | **Susie Q** | **F** | **L73Q/-** | **0** |
| **102** | **Jane** | **F** | **+/-** | **2** |
| **103** | **Jane** | **F** | **+/-** | **2** |
| **104** | **Jane** | **F** | **+/-** | **0** |
| **105** | **Susie Q** | **M** | **+/L73Q** | **0** |
| **106** | **Susie Q** | **F** | **+/L73Q** | **0** |
| **107** | **Jane** | **M** | **+/+** | **2** |

| | | | | |
|---|---|---|---|---|
| **108** | **Jane** | **F** | **+/-** | **2** |
| **109** | **Jane** | **M** | **-/-** | **0** |
| **110** | **Susie Q** | **F** | **-/-** | **0** |
| **111** | **Susie Q** | **M** | **+/-** | **0** |
| **112** | **Susie Q** | **F** | **+/L73Q** | **1** |
| **113** | **Susie Q** | **M** | **-/-** | **0** |
| **114** | **Jane** | **F** | **+/-** | **2** |
| **115** | **Jane** | **M** | **+/-** | **2** |
| **116** | **Jane** | **M** | **+/+** | **2** |
| **117** | **Jane** | **M** | **+/+** | **1** |
| **118** | **Jane** | **M** | **+/-** | **2** |
| **119** | **Jane** | **M** | **+/-** | **1** |
| **120** | **Jane** | **M** | **+/-** | **2** |
| **121** | **Jane** | **M** | **+/-** | **2** |
| **122** | **Susie Q** | **F** | **+/-** | **0** |
| **123** | **Susie Q** | **M** | **L73Q/-** | **0** |
| **124** | **Susie Q** | **M** | **+/-** | **1** |

**SI Table 2 Zebrafish mutations**

| name | aa mutation | nucleotide mutation | phenotype (*dnd1* mut/-) |
|---|---|---|---|
| **m1** | **p.Q41_R42del** | **g.732_737del** | **del6/- sterile males n=3** |
| **m2** | **p.I83_G84del** | **g.7099_7104del** | **del6/- sterile males n=4** |
| **m3** | **p.A105_Y107del** | **g.7164_7172del** | **del9/- sterile males n=5** |
| **m4** | **p.S195fs** | **g.7435_7438del** | **m4/- sterile males n=2** |
| **m5** | **p.A194_S195del** | **g.7431_7436del** | **del6/- sterile males n =2** |
| **insT** | **p.S82_I83insT** | **g.7099_CCA_ins** | **hypomorph** |
| **Δ62** | **p.[P230del;D253_D313del] (Δ62)** | **g.[10532_10534del; 10601_10783]** | **Δ62aa complex mutation. Two females Δ62/null fertile no effect.** |
| **Δ83** | **p.P230_R312del (Δ83)** | **g.10530_10778del** | **Δ83aa deletion in linker region. One female Δ83/null no effect.** |
| **L79Q** | **p.L79Q** | **g.7087_7088delins_AG** | **hypomorph** |
| **KO** | **FS** | **g.7088_7089del** | **sterile** |
| **KO** | **FS** | **g.7163_7167del** | **sterile** |
| **KO** | **FS** | **g.7082_7085del** | **sterile** |

**SI Table 3 Oligos and sgRNAs**

| name | type | sequence 5'-3' |
|---|---|---|
| **S-dnd** | **sgRNA** | GGGCCCACGGCACGGAACAG |

| | | |
|---|---|---|
| **S-dnd-miseq-F** | **primer** | TCTTTCCCTACACGACGCTCTTCCGATCTCAAGACAGAGCTGACGTTT |
| **S-dnd-miseq-R** | **primer** | TGGAGTTCAGACGTGTGCTCTTCCGATCTCTTGCAAGTCAAAGCCAATC |
| **S-dnd-F** | **primer** | AAGTTCCACCATTACACTGCTT |
| **S-dnd-R** | **primer** | TACATGCATCATTCCCACCCC |
| **Z-dnd-Q** | **sgRNA** | TGCCGATGCTCTGGAAGAGA |
| **Z-dnd-Q-hdr** | **hdr ssODN** | ACGACGTGTACGAGGACCGCCTGATTCCTCAGTTCCAGAGCATCGGCACCATTTACGAGTTTCGCCTCATGATGAACTTCAGCGGGCAGA |
| **Z-Q-miseq-A-F** | **primer** | TCT TTC CCT ACA CGA CGC TCT TCC GAT CTA TTC AGT GTT GTT TCT GCC TCA |
| **Z-Q-miseq-A-R** | **primer** | TGG AGT TCA GAC GTG TGC TCT TCC GAT CTA AGA GGG TCA CCG TAC TTA GCA |
| **Z-dnd-B-F** | **primer** | CAGTGTTGTTTCTGCCTCAAAG |
| **Z-dnd-B-R** | **primer** | TTTCATGGACTTTTGAGCAATTT |
| **Z-dnd-A-F** | **primer** | GCAAACAGTTTAACTTTTCGGTCGA |
| **Z-dnd-A-R** | **primer** | TCCCCTCATCTACAAATCAATCTCC |
| **Z-dnd-C-F** | **primer** | AACCGGTACGGCATTTCCAT |
| **Z-dnd-C-R** | **primer** | CATATTGCGGAGAGCCGAGT |
| **Z-dnd-A** | **sgRNA** | TAACCCAAGTCAATGGGCAG |
| **Z-dnd-B1** | **sgRNA** | AAAACCTCACAGCCCGAACC |
| **Z-dnd-B2** | **sgRNA** | CACTTTCTTAGCCATGGATG |
| **Z-dnd-C1** | **sgRNA** | GCGTGTCGAGGACACTCCCC |
| **Z-dnd-C2** | **sgRNA** | TCCTCTCTTCCGGGCTGTTG |
| **Z-dnd-C3** | **sgRNA** | CTCCCCATAAGGCCGAGAGA |
| **Z-dnd-F1** | **sgRNA** | GAACTTCAGCGGGCAGACCC |
| **Z-dnd-F2** | **sgRNA** | CTTAGCATAGGCGAAGCCCC |
| **Z-dnd-F3** | **sgRNA** | AGGGTCACCGTACTTAGCAT |
| **Z-dnd-Q1** | **sgRNA** | CGTAAATGGTGCCGATGCTC |
| **Z-dnd-Q2** | **sgRNA** | ATCCCTCTCTTCCAGAGCAT |

**Note: S- prefix refers to salmon components, while Z- prefix refers to zebrafish components.**
